# Evolutionary analysis of zinc acquisition identifies MpZIP1 and MpZIP2 as zinc transporters in *Marchantia polymorpha*

**DOI:** 10.64898/2026.12.04.771424

**Authors:** Marco Voccia, Linnka Lefebvre-Legendre, Felix Rico-Resendiz, Marie Barberon, Kevin Robe

**Affiliations:** Department of Plant Sciences, University of Geneva, 1205 Geneva, Switzerland

## Abstract

Zinc is an essential micronutrient for plant growth and development. While zinc uptake in angiosperms and green algae has been well characterized, the mechanisms underlying zinc acquisition in earliest-diverging land plant lineages, particularly liverworts, remain largely unknown. Characterizing metal transporters in these lineages is crucial to understanding the mineral nutrition in early land plants and the key evolutionary innovations that contributed to terrestrialization. Here, we investigated the ZIP family of metal transporters in *Marchantia polymorpha* and identified MpZIP1 and MpZIP2 as prime candidates for zinc acquisition.

## Introduction

The colonization of land by plants roughly 450 million years ago required a drastic shift from a homogeneous aquatic environment to a heterogeneous terrestrial environment (Bowman et al., 2017). This transition exposed early land plants to nutrient fluctuations, forcing them to evolve specialized mechanisms to manage both excess and deficiency of these nutrients. Among land plants, bryophytes represent the earliest-diverging group and thus occupy a critical phylogenetic position for understanding the transition from aquatic to terrestrial environments, among them the acquisition of essential minerals from the soil. Because trace elements are often present in the soil solution in low amounts, plants must use high-affinity transport systems to acquire these ions. While iron (Fe) acquisition strategy has been successfully documented in the non-vascular liverwort *Marchantia polymorpha* (hereafter referred to as *M. polymorpha)*, demonstrating an ancestral conservation of the reduction-based Strategy I, the mechanisms governing the uptake of other critical transition metals remain poorly understood in this species (Brumbarova et al., 2015; Lo et al., 2016). Among them, zinc (Zn) is a vital structural and catalytic cofactor required across all six enzyme classes (oxidoreductases, transferases, hydrolases, lyases, isomerases, and ligases). Present in nearly 10% of eukaryotic proteomes, Zn drives fundamental cellular enzymes such as RNA polymerases and superoxide dismutases (Palmer & Guerinot, 2009; Stanton et al., 2022). Conversely, excessive Zn accumulation is cytotoxic, as free Zn^2+^ ions can displace other essential divalent cations such as Fe^2+^ and manganese (Mn^2+^) from protein binding sites and promote reactive oxygen species (ROS) generation (Feigl et al., 2014). Plants must therefore maintain strict Zn homeostasis through tightly regulated uptake, distribution, and sequestration mechanisms. Despite its importance, the mechanisms of Zn uptake in early terrestrial plants remain uncharacterized. Across all domains of life, including eukaryotes, the uptake of metal cations across the plasma membrane into the cytosol is primarily mediated by dedicated membrane proteins, the Zrt-, Irt-like Protein (ZIP) transporter family, alongside potential contributions from NRAMP (Natural Resistance-Associated Macrophage Protein) transporters and non-selective cation channels (NSCCs) (Curie et al., 2000; Guerinot, 2000; Demidchik & Maathuis, 2007). In vascular plants, ZIP-mediated Zn uptake is strictly controlled at both transcriptional level, notably via the conserved F-group bZIP transcription factors bZIP19 and bZIP23 that bind Zinc Deficiency Response Elements (ZDREs) and post-translational level through metal-induced endocytosis, cycling and vacuolar degradation (Assunção et al., 2010; Barberon et al., 2011, 2014; Dubeaux et al., 2018). Whether these regulatory mechanisms and the structural determinants of metal selectivity are conserved in early diverging land plants remain largely unknown. Lacking true roots and relying on unicellular rhizoids for substrate anchorage and exploration, *M. polymorpha* possesses a streamlined genome with minimal genetic redundancy. Notably, *M. polymorpha* possesses only 5 *ZIP* genes, contrasting sharply with the extensive gene duplication observed in angiosperms (with for example 15 *ZIPs* in *Arabidopsis thaliana* and 16 *ZIPs* in *Oryza sativa*) making it a model of choice to study the ancestral function of ZIPs in metal transport. In this study, we provide a comprehensive functional characterization of the ZIP transporter family in *M. polymorpha*. By combining physiological, expression and ionomic analysis with complementation assays in yeast and *Arabidopsis*, we characterized *M. polymorpha*’s response to Zn deficiency and dissect the contribution of MpZIPs to Zn accumulation. We provide robust evidence that *MpZIP1* and *MpZIP2*, expressed in rhizoids under Zn limitation, encode 2 key transporters involved in Zn acquisition in *M. polymorpha*, filling a critical gap in our understanding of this transition metal homeostasis at the base of the land plant lineage. We also provide evidence that *MpZIP4* and *MpZIP5*, two *M. polymorpha* close orthologs to the copper (Cu) transporter *AtZIP2* (Robe et al., 2025; Wintz et al., 2003), also function in Cu transport, expanding the functional repertoire of ZIP transporters beyond Zn transport in *M. polymorpha*.

## Results

### Zn deficiency affects *Marchantia* development

To investigate the effect of Zn deficiency on *M. polymorpha*, we grew WT male plants Takaragaike-1 (Tak-1) on control Hoagland (Zn-sufficiency, 1 µM Zn; + Zn) and Zn deficient (0 µM Zn; -Zn) conditions. After three weeks of growth on horizontal plates under -Zn conditions, the plants showed a significant reduction in both thalli area, fresh weight (FW) and chlorophyll content compared to those grown in +Zn conditions (Figure 1A-D). Interestingly, plants grown under Zn deficiency developed longer rhizoids and a much more profuse and elongated rhizoid network. Because counting individual rhizoids proved difficult, we quantified this response by measuring the area colonized by rhizoids relative to the thallus surface area under both control and -Zn conditions, revealing a significantly higher rhizoid-to-thallus projected area ratio compared to Zn-sufficient plants (Figure 1E-G, Figure S1). To confirm that these changes were indeed associated with Zn deficiency and to examine the putative compensatory mineral shifts in such condition, we performed an ionomic analysis. This also allowed us to determine whether nutritional compensations are conserved across evolutionarily distant groups, such as between *Arabidopsis* and *M. polymorpha.* For this purpose, we conducted an Inductively Coupled Plasma - Optical Emission Spectrometry (ICP-OES) analysis of mineral content in the thalli of 3-week-old plants grown under +Zn or -Zn conditions. As expected, Zn was nearly undetectable for plants grown under -Zn conditions (Fig 1H, Table S1). Moreover, we observed significant reductions in the content of potassium (K), sodium (Na) and Cu in plants grown in -Zn compared to those grown in +Zn while the level of calcium (Ca) was increased in Zn-deficient plants. The level of Fe, magnesium (Mg), Mn and molybdenum (Mo) remained largely unaffected by Zn deficiency.

**Figure 1:**
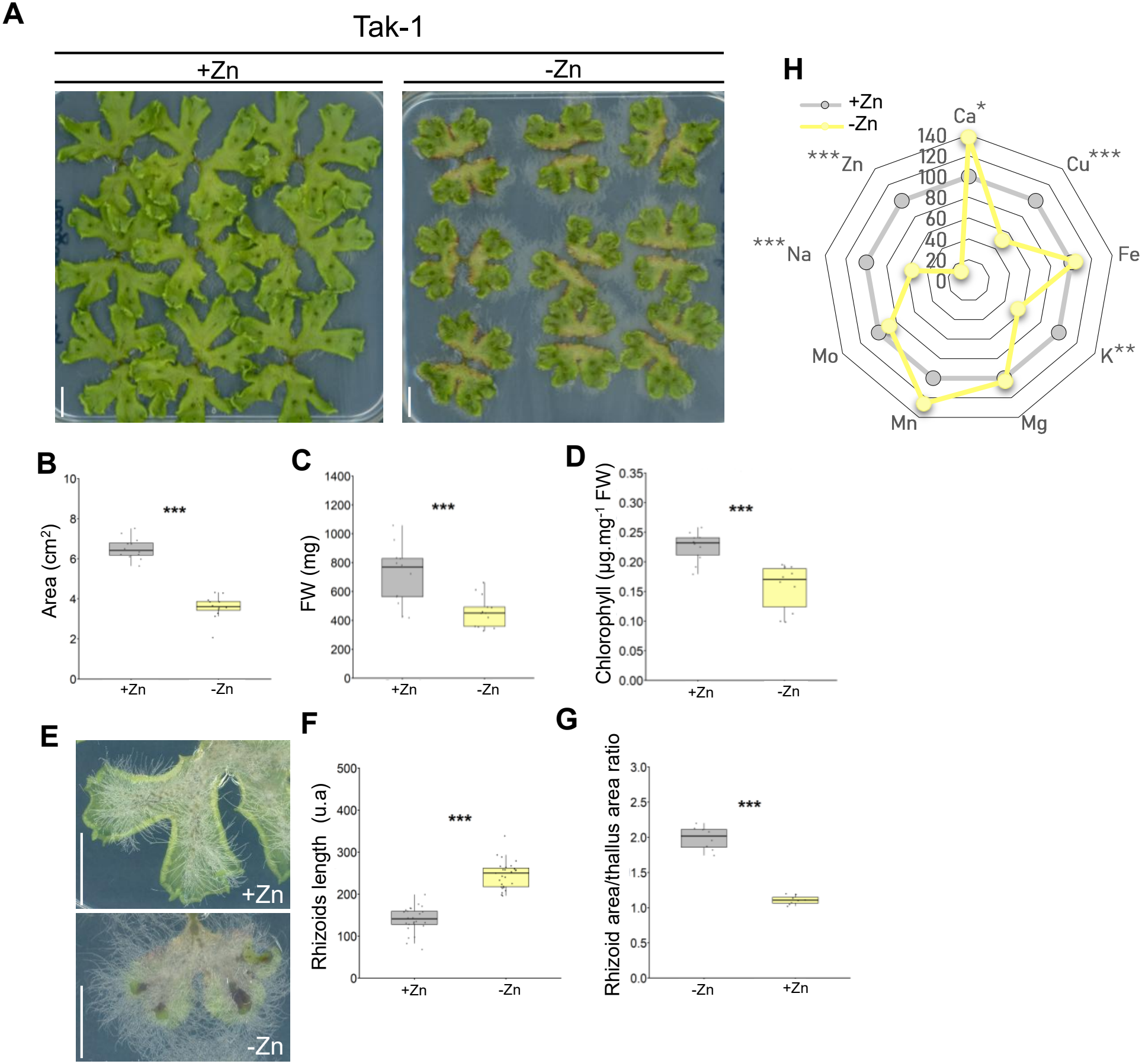
Zinc deficiency affects *M. polymorpha* development and ionome. (**A**) Representative images showing Tak-1 thalli grown under Zn-sufficient (+Zn, left) and Zn-deficient (-Zn, right) conditions. Plants were grown for 30 days. Scale bar = 1 cm. (**B**) Area, (**C**) fresh weight (FW) and (**D**) chlorophyll content of the thalli of Tak-1 grown under +Zn (grey) and -Zn (yellow) for 3 weeks. (**E**) Close up view images showing Tak-1 rhizoids from plants shown in (A) and S1A. Scale bar = 1 cm. (**F**) Rhizoids length and (**G**) rhizoids area to thallus area ratio of plants grown under +Zn (grey) and -Zn conditions (yellow). For (**B**), (**C**), (**D**), (**F**) and (**G**) data are represented as a boxplots with individual data overlaid. Black lines of the boxplots represent the median. Each dot represents one biological replicate. n ≥ 10 for B, C, D, F and n ≥ 8 for G. Statistically significant differences were determined using Student’s t-test, Welch’s t-test, or the Wilcoxon rank-sum test depending on normality and variance assumptions (\**P* < 0.05, \*\**P* < 0.01, \*\*\**P* < 0.001). (**H**) Thalli ionome of Tak-1 plants grown for 3 weeks under +Zn or -Zn conditions on horizontal plates. Data are represented relative to +Zn conditions, set at 100, and correspond to the average values from 4 independent pools, each consisting of at least 2 plants. Numerical values are presented in Table S1. Statistically significant differences for each element were determined using Student’s t-test, Welch’s t-test, or the Wilcoxon rank-sum test depending on normality and variance assumptions (*P < 0.05, P < 0.01, ***P < 0.001).

### Zn deficiency induces *MpZIP1*, *MpZIP2* and *MpZIP3* expression

*M. polymorpha* genome is predicted to contain 8 genes encoding putative ZIP transporters based on similarities, but only 5 exhibit a high degree of conservation in terms of protein sequence and predicted structure (Figure 2A, Figure S2) and were annotated MpZIP1-5 (Lo et al., 2016, Rodrigues et al., 2023) with the remaining 3 clustering away from the other MpZIPs and structurally differing from the canonical ZIPs (Figure S2A, S2B). Consequently, we did not investigate their putative role in metal transport in this study and focused on the 5 conserved MpZIPs (Figure S2A, S2C). To investigate the evolutionary relationships between *M. polymorpha* and *Arabidopsis* ZIP transporters, we performed a phylogenetic analysis of their protein sequences. Clustering of MpZIP and AtZIP proteins reveals several distinct clades, with MpZIP1, MpZIP2 and MpZIP3 clustering together and in close proximity to the Zn transporters AtZIP4, AtZIP9, and AtIRT3 (Figure 2A) (Lee et al., 2021). On the other end, MpZIP4 and MpZIP5 cluster together and are more related to AtZIP2 and AtZIP11, previously shown to be involved in Cu transport (Grotz et al., 1998, Robe et al., 2025). Structurally, MpZIP1, MpZIP2, and MpZIP3 are predicted to possess only 8 transmembrane helices (TMHs), lacking the first N-terminal helix, whereas MpZIP4 and MpZIP5 are predicted to have 9 TMHs, similarly to most AtZIP proteins (Figure S2A). All *M. polymorpha* ZIP proteins are also predicted to possess a cytosolic loop and harbor conserved residues known to be crucial for ZIP function and regulation, such as histidine (His) at position 96 (Figure S2A, S2C, Rogers et al., 2000).

**Figure 2:**
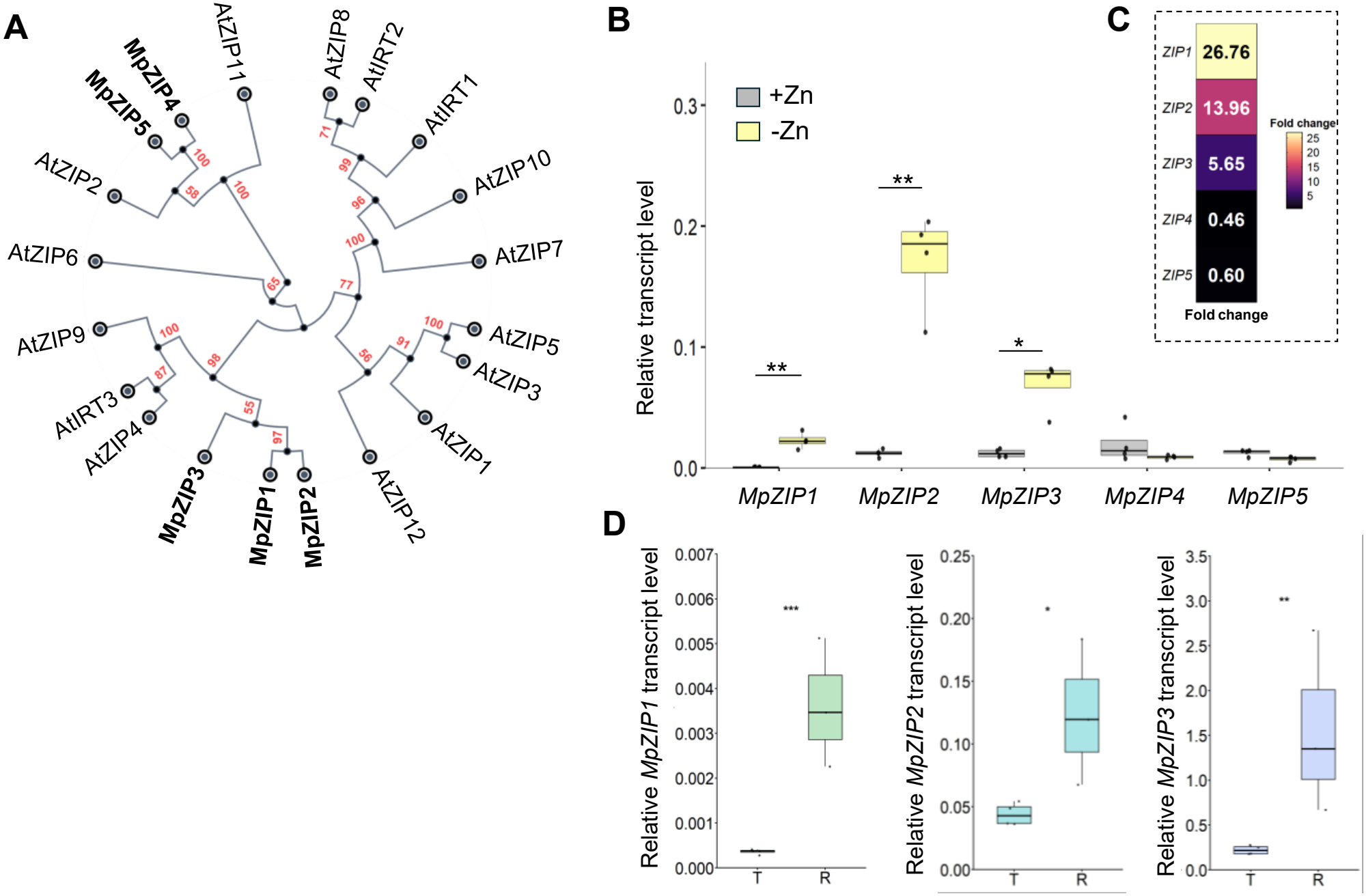
Zinc deficiency affects *M. polymorpha ZIPs* expression. (**A**) Phylogenetic tree of the 15 members of AtZIP and the 5 members of MpZIP (highlighted in bold). The tree was generated using protein sequences with Phylogeny.fr. (**B**) Relative transcript levels of *MpZIP* in Tak-1 plantsgrown 2 weeks under control conditions (+Zn, grey) or Zn-deficient (-Zn; yellow) conditions. Each dot represents one biological replicate. n=3 to 4, each biological replicate corresponding to a pool of at least 2 independent plants. (**C**) Heatmap representing expression fold changes of individual *MpZIP* genes under -Zn relative to +Zn from (B). (**D**) Relative transcript levels of *MpZIP1*, *MpZIP2* and *MpZIP3* in thallus without rhizoid (T) or rhizoid alone (R) from Tak-1 plants grown vertically for 3 weeks under Zn-deficient conditions. n = 3 to 4; each biological replicate is a pool of at least 2 independent thallus or rhizoid samples collected from at least 5 plants. (**B**), (**D**) Data are represented as a boxplot with individual data overlaid. Black lines of the boxplots represent the median. Statistically significant differences were determined on log2-transformed values using Student’s t-test, Welch’s t-test, or the Wilcoxon rank-sum test depending on normality and variance assumptions (*\*P* < 0.05, \*\**P* < 0.01, \*\*\**P* < 0.001).

To identify candidate Zn transporters among *M. polymorpha* ZIP family, the expression of the 5 *MpZIP* genes was assessed by RT-qPCR under Zn-sufficient and Zn-deficient conditions. Plants were first analyzed as a whole, without separating rhizoids from thallus tissues, to provide an initial assessment of the overall transcriptional response to Zn availability. *MpZIP1*, *MpZIP2* and *MpZIP3* were significantly induced under Zn deficiency, although the magnitude of the response differed between genes (Figure 2B, 2C). *MpZIP1* and *MpZIP2* showed the strongest induction under -Zn compared with +Zn conditions (fold changes around 26 and 14, respectively), whereas the increase in *MpZIP3* expression was more moderate (fold changes around 5) (Figure 2B, 2C). In contrast, *MpZIP4* and *MpZIP5* showed no significant change in expression in response to Zn deficiency (Figure 2B, 2C). Given that rhizoids in bryophytes are functionally analogous to the roots and root hairs of vascular plants (Kanno et al., 2026), we wondered whether MpZIP transporters were preferentially expressed in rhizoids or thallus where they could play a role in transport from the rhizosphere. For this purpose, we focused on *MpZIP1*, *MpZIP2* and *MpZIP3* which are upregulated under Zn deficiency, dissected rhizoids from thallus of plants grown under Zn deficiency and compared their expression in both organs. Interestingly, transcript levels of these 3 *MpZIP* genes were much higher in rhizoids than in thallus (Figure 2D), supporting a potential role for rhizoids in Zn and other metal acquisition in this species. Altogether, these results identify *MpZIP1* and *MpZIP2* as the most strongly Zn-responsive members of the *M. polymorpha* ZIP family, while *MpZIP3* is induced to a lesser extent. Together, these findings suggest that these three *MpZIP* genes play a role in Zn homeostasis.

### MpZIPs display differential zinc transport capacity in yeast

To assess the Zn transport capacity of the 5 MpZIP proteins, a heterologous complementation assay was performed in *Saccharomyces cerevisiae u*sing the *zrt1/zrt2Δ* double mutant strain, which is defective in both high- and low-affinity Zn uptake systems (Zhao & Eide, 1996). As previously reported, the expression of AtZIP3 in *zrt1/zrt2Δ* efficiently restored growth under Zn-limiting conditions (Milner et al., 2013) obtained by adding EGTA to chelate cations such as Zn^2+^. Among the *M. polymorpha* ZIP transporters, MpZIP1, MpZIP2 and MpZIP4 rescued the growth defect of *zrt1/zrt2Δ* mutant, suggesting Zn transport activity in this system (Figure 3A). MpZIP5 also promoted growth under Zn limitation, although only partial complementation was observed compared to MpZIP1, MpZIP2 and MpZIP4. In contrast, MpZIP3 displayed very limited complementation under the tested conditions. This phenotype is consistent with previous evidence implicating MpZIP3 in Fe transport and suggested a limited capacity for Zn transport in this system (Lo et al., 2016). To test if the expression of *MpZIP*s in the *zrt1/zrt2Δ* mutant indeed restored Zn acquisition, we quantified Zn content in the corresponding strain transformed with *AtZIP3* or the individual *MpZIP*. As expected, expression of *AtZIP3* in the *zrt1/zrt2Δ* mutant led to an increased Zn content, approximately twofold higher, compared to the mutant transformed with the empty vector (Figure 3B). Supporting their role in Zn transport, as indicated by the drop assays, expression of the *MpZIP*s also led to increased Zn content in the *zrt1/zrt2Δ* background. Specifically, *MpZIP1*, *MpZIP2*, and *MpZIP3* showed the highest Zn accumulation, followed by *MpZIP4*, and finally *MpZIP5*. Surprisingly, expression of *MpZIP3* in the *zrt1/zrt2Δ* mutant led to increased Zn accumulation despite barely any growth complementation. Altered uptake of other elements in this line could potentially contribute to this effect and would require additional experiments to clarify this apparent discrepancy. Taken together, the yeast complementation observed with MpZIP1 and MpZIP2 combined with their pronounced transcriptional induction under Zn deficiency indicate that they can contribute to Zn transport, making them strong candidates for Zn uptake from the soil environment in *M. polymorpha.* Additionally, our yeast complementation assays suggest also a role of MpZIP4 and MpZIP5 in Zn transport despite not being induced in Zn-deficiency but questions the function of MpZIP3 in Zn transport.

**Figure 3:**
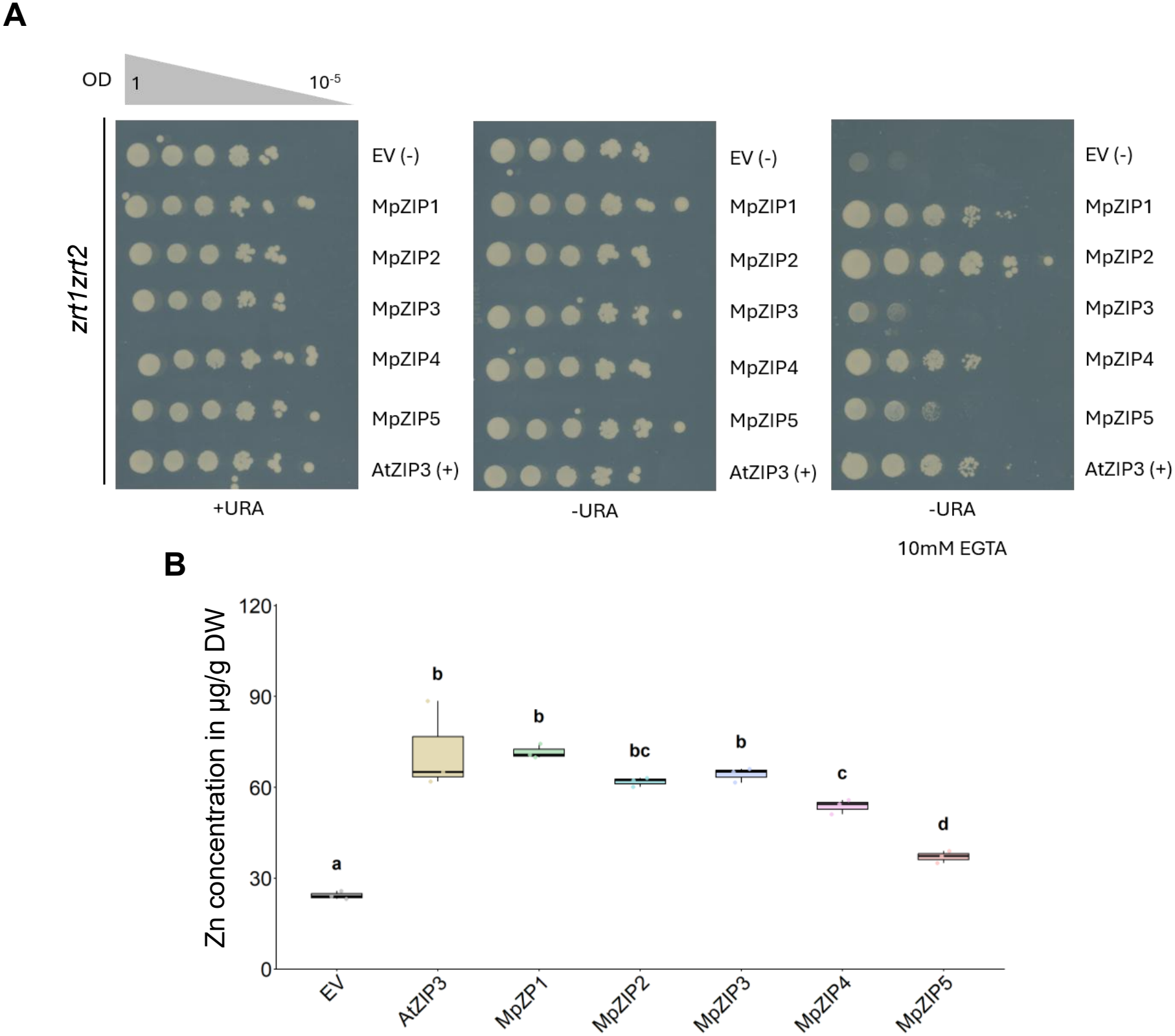
Complementation of a yeast zinc uptake mutant with *MpZIP* genes. **(A)** Growth of *zrt1zrt2* yeast mutant (Zn uptake) transformed with the empty vector (EV) pDR196 (negative control), with pDR196 containing *AtZIP3* (positive control) or with pDR196 containing the five *MpZIP*. Ten-fold serial dilutions of overnight grown liquid cultures were spotted on +Ura medium, -Ura medium containing or not 10 mM EGTA (used to limit Zn^2+^ availability). Images were taken after 6 days of growth at 28°C. (**B**) Zn content from *zrt1zrt2* lines described in (A). Cells were grown overnight in liquid SD-URA. Each biological replicate corresponds to an independent overnight culture (n=3 to 4). Data are represented as a boxplot with individual data overlaid. Black lines of the boxplots represent the median. Statistically significant differences between genotypes were determined by one-way ANOVA followed by Fisher’s LSD test (P < 0.05; different letters indicate significant differences between genotypes).

### Overexpression of *MpZIPs* affects Zn and Cu content in *Arabidopsis* roots

To obtain an initial assessment of the metal transport capacity of *M. polymorpha* ZIP proteins in plants, all 5 *MpZIP* coding sequences were overexpressed under the constitutive *35S* promoter from the Cauliflower Mosaic Virus (*CaMV 35S)* in *Arabidopsis* WT plants (Figure S3). Plants were grown on Hoagland medium under Zn-sufficient conditions for 3 weeks and root elemental content was analyzed by ICP-OES. We measured Cu, Fe, Mn and Zn content but also K as a non-ZIP substrate element, to distinguish between element-specific transport defects and overall physiological changes in nutrient accumulation. The resulting elemental profiles revealed distinct patterns of metal accumulation among the 5 MpZIP. Overexpression of *MpZIP2* and *MpZIP4* resulted in increased root Zn accumulation, providing support for their capacity to mediate Zn transport in plants (Figure 4A). Overexpression of *MpZIP1, MpZIP5* and *MpZIP3* however did not lead to statistically significant increases in root Zn content compared with WT, although non-significant trends toward higher Zn levels in MpZIP1 and MpZIP5 lines and lower Zn levels in MpZIP3 lines were observed. We also observed an interesting accumulation pattern for Cu with the overexpression of *MpZIP4* and *MpZIP5* leading to strong Cu accumulation (∼5-fold), and *MpZIP1* and *MpZIP2* overexpression associated with a slight increase in Cu levels (∼1.5-fold). Surprisingly, no difference for Mn and Fe was observed for any of the MpZIPs including the previously characterized Fe transporter *MpZIP3* (Lo et al., 2016). Furthermore, K content remained comparable across genotypes, reinforcing the reliability and robustness of the observed metal accumulation patterns.

**Figure 4:**
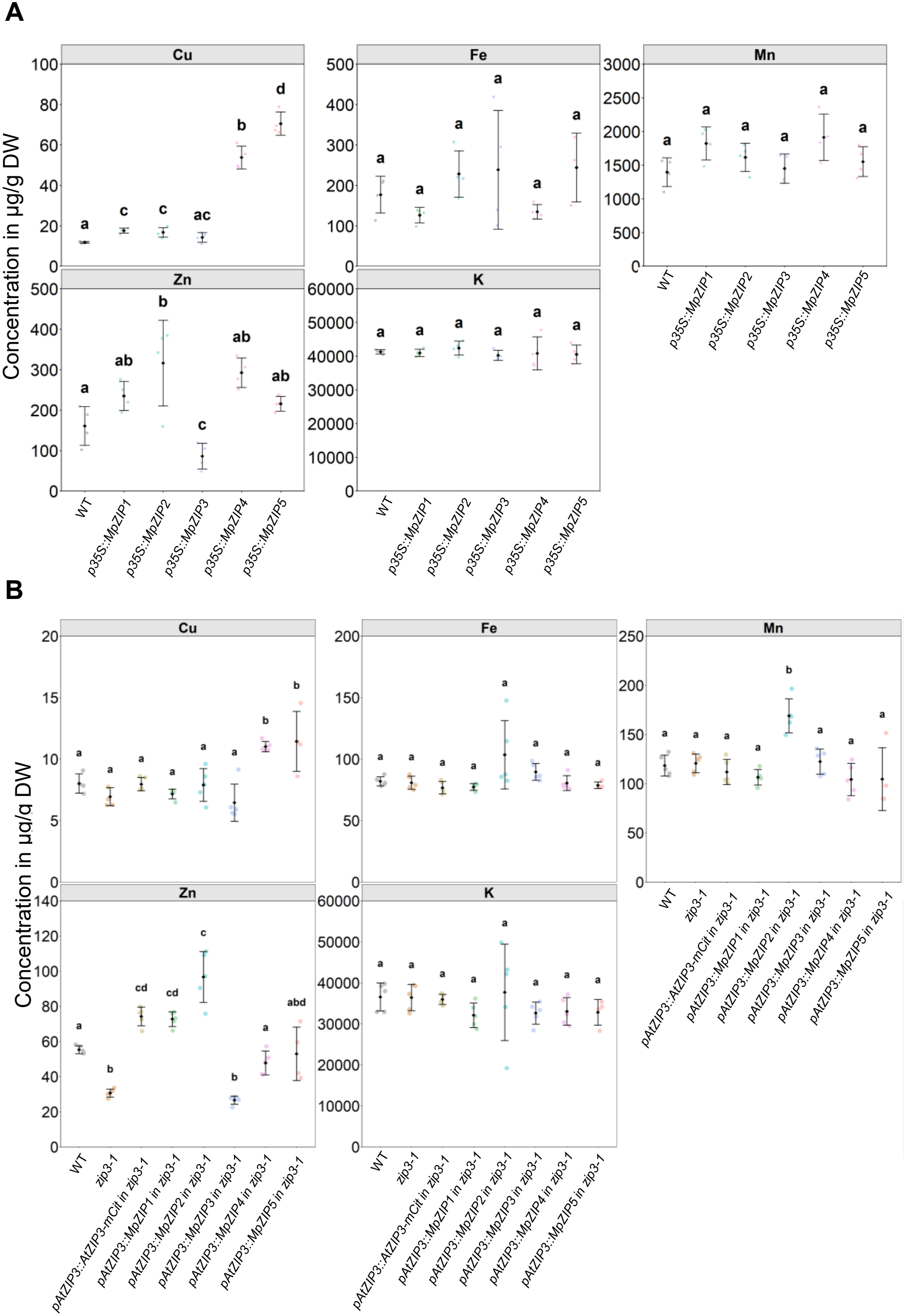
*MpZIP* expression in *Arabidopsis* affects metal content. (**A**) Metal content in *Arabidopsis* roots of WT plants and *MpZIP1-5* overexpressing lines grown for 3 weeks on control Hoagland media agar plates. (**B**) Metal content in *Arabidopsis* shoots of WT plants, *zip3-1* mutant, and *zip3-1* mutant expressing *MpZIP* individually under *pAtZIP3* promoter grown 3 weeks on soil. For (**A**) and (**B**), for each biological replicate, 3 to 4 independent T1 plants were pooled (n = 4). Data are presented as mean ± SD with individual data overlaid. Statistically significant differences between genotypes were evaluated per element on raw values by one-way ANOVA followed by Tukey’s HSD test, or by Welch’s ANOVA followed by pairwise Welch t-tests with Holm p-value adjustment depending on normality and variance assumptions (P < 0.05; different letters indicate significant differences between genotypes).

### MpZIP1 and MpZIP2 restore Zn accumulation in the *Arabidopsis zip3* mutant

Because overexpression driven by the *CaMV 35S* promoter can trigger artifacts due to ectopic overexpression, utilizing an endogenous promoter-swap strategy would ensure native tissue specificity while maintaining physiologically relevant expression levels. To further investigate the metal transport capacity of *M. polymorpha* ZIP proteins, a functional complementation approach was conducted in *Arabidopsis* using the previously characterized *zip3-1* mutant background (Robe et al., 2025). AtZIP3 has been described as a Zn transporter involved in Zn uptake, and its loss of function results in reduced Zn accumulation in shoots. To assess whether MpZIP proteins could functionally substitute for AtZIP3 in Zn transport, the coding sequences of the 5 MpZIP proteins were placed under the control of *pAtZIP3* promoter and introduced into the *Arabidopsis zip3-1* mutant background (Figure S4). The *pAtZIP3* promoter is mostly active in the root epidermis and cortex but also weakly in the root vasculature and is induced by Zn deficiency (Ochoa Tufiño et al., 2025; Robe et al., 2025). Under the conditions tested, *zip3-1* mutant displayed approximately twofold lower shoot Zn content than WT, whereas expression of a previously characterized functional AtZIP3-mCitrine tagged fusion under its native promoter restored Zn accumulation, even exceeding WT levels, thus validating the complementation system (Figure 4B, Robe et al., 2025). Expression of MpZIP1 and MpZIP2 substantially increased shoot Zn accumulation to similar levels, providing strong support for their Zn transport capacity in plants. MpZIP4 and MpZIP5 also significantly restored the reduced Zn accumulation of the *zip3-1* mutant, although the accumulation of Zn was lower. In contrast, *MpZIP3* expression did not increase shoot Zn accumulation relative to the mutant, suggesting that it cannot transport Zn in this system. To determine whether the effects of *MpZIP* expression extended beyond Zn, the accumulation of additional mineral elements was examined. The most pronounced effect was observed for Cu, whose accumulation was significantly increased in MpZIP4- and MpZIP5-expressing plants. Moderate increases were also detected for Mn in MpZIP2-expressing plants in comparison to the WT and *zip3-1* mutant (Figure 4B). In contrast, K remained comparable across genotypes. This overall pattern supports the interpretation that MpZIP expression affects specific metal pools rather than causing a general alteration of shoot mineral composition. Taken together, these results provide evidence for distinct metal-related activities among the MpZIP proteins in plants with MpZIP1 and MpZIP2 primarily involved in Zn acquisition.

### Exploring additional metal transport capacity among MpZIPs

Although MpZIP3 is to date the only *M. polymorpha* ZIP protein shown to function in Fe acquisition, several other family members (*MpZIP2, MpZIP4* and *MpZIP5*) were shown to be upregulated under Fe deficiency (Lo et al., 2016). To clarify the potential Fe transport activity across the family, the 5 MpZIP proteins were expressed in the *ferrous transport 3 ferrous transport 4* (*fet3fet4)* yeast mutant, which lacks both high- and low-affinity Fe uptake systems system (Dix et al., 1994). It is noteworthy that none of the MpZIP proteins produced a strong rescue of the mutant growth defect under the conditions tested (Figure 5A). Nevertheless, MpZIP4 promoted partial growth, while a weak growth improvement was also observed for MpZIP1 and MpZIP3. In contrast, MpZIP2 and MpZIP5 did not show detectable complementation. To investigate the potential Fe transport activity in plants, the 5 MpZIP coding sequences were overexpressed in the *Arabidopsis iron-regulated transporter 1* (*irt1*) mutant background (Figure 5B, Varotto et al., 2002). *AtIRT1* encodes a ZIP transporter shown to function as a high-affinity Fe transporter required for Fe uptake in *Arabidopsis* roots, with its loss of function resulting in a severe growth reduction and chlorosis (Vert et al., 2002). As a control, overexpression of *AtIRT1* gene under the *35S* promoter efficiently restored the mutant phenotype, as indicated by recovery of both plant growth and chlorophyll content (Figure 5B-D). However, none of the 5 MpZIP proteins restored the *irt1* mutant phenotype. In particular, neither plant FW nor chlorophyll content was recovered by expression of MpZIP1-MpZIP5, suggesting that MpZIP have limited Fe transport capacity in plants or that specific post-translational regulation, subcellular targeting, or host-specific cofactors are required for their Fe-related activity.

**Figure 5:**
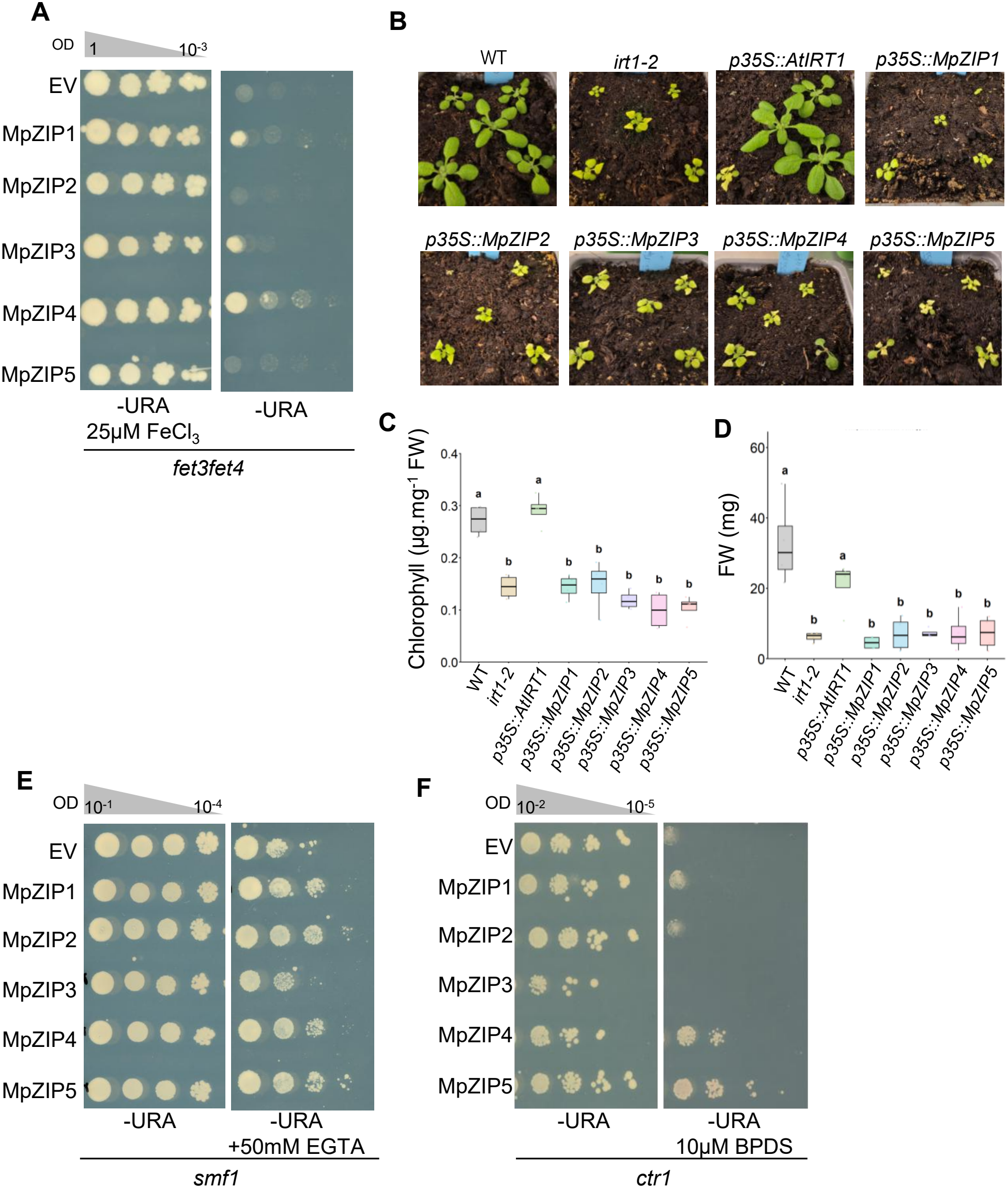
Exploring MpZIP function in other divalent metal transport. (**A**) Growth of the yeast *fet3fet4* (Fe uptake) mutant transformed with the empty vector (EV) pDR196 (negative control) or with pDR196 containing the 5 *MpZIP*. Ten-fold serial dilutions of overnight grown liquid cultures were spotted on -Ura medium containing or not 25 μM FeCl_3_. (**B**) Representative images of WT plants, *irt1-2* mutants and different *p35S::MpZIP* T1 lines grown 3 weeks on soil. Scale bars: 1 cm. (**C**) Chlorophyll and (**D**) fresh weight (FW) content of plants shown in (B). n= 4 to 5. Data are represented as a boxplot with individual data overlaid. Black lines of the boxplots represent the median. Statistically significant differences between genotypes for each trait were determined by one-way ANOVA followed by Tukey’s HSD test, or by Welch’s ANOVA followed by pairwise Welch t-tests with Holm p-value adjustment depending on normality and variance assumptions (*P* < 0.05; different letters indicate significant differences). Growth of the (**E**) yeast *smf1* (Mn uptake) mutant and **(F**) yeast *crt1* (Cu uptake) mutant transformed with an empty vector (EV) pDR196 (negative control) or with pDR196 containing the 5 *MpZIP*. Ten-fold serial dilutions of overnight grown liquid cultures were spotted on -Ura medium containing or not 50 mM EGTA or 10 μM BPDS. A, E, F Images were taken after 4 to 6 days of growth at 28°C.

The ionomic analyses performed in plants (Figure 4) suggested potential additional Cu and Mn transport capacity within the MpZIP family. To further test this hypothesis, yeast complementation assays were performed to investigate their potential transport activities for these metals. To investigate Mn transport capacity, we took advantage of the s*uppressor of mitochondria import function 1* (*smf1*) yeast strain, defective in high affinity Mn uptake system (Supek et al., 1996). On Mn-limited availability (by addition of 50 mM EGTA), we observed a slight improvement of *smf1* growth when transformed with MpZIP1, MpZIP2, MpZIP4 and MpZIP5, while no improvement was observed for MpZIP3 (Figure 5E). These data suggested that 4 out of the 5 MpZIPs could also transport Mn, although ionomic data from *Arabidopsis* expressing MpZIP only supported a putative role for MpZIP2 in Mn transport. Finally, the potential Cu transport was assessed using the s*accharomyces cerevisiae copper transport protein 1* (*ctr1)* yeast mutant, which is defective in high-affinity Cu uptake system (Dancis et al., 1994). The 5 *M. polymorpha* ZIP proteins were individually expressed in this strain, and growth under Cu-limiting conditions obtained by addition of bathophénanthrolinedisulfonate (BPDS), an Fe chelator that also binds Cu as previously reported (Hassett & Kosman, 1995). We observed that MpZIP4 and MpZIP5 promoted *ctr1* growth under Cu-limiting conditions (Figure 5F), indicating that both proteins can complement Cu uptake-defects in this heterologous system. In contrast, MpZIP1, MpZIP2 and MpZIP3 did not improve *ctr1* growth under the conditions tested. Together with the Cu overaccumulation observed in *Arabidopsis* (Figure 4), these results provide convergent evidence supporting Cu transport activity of MpZIP4 and MpZIP5. Taken together, these experiments extend the functional characterization of the *M. polymorpha* ZIP family pointing to functional specialization across its members with MpZIP1 and MpZIP2 primarily mediating Zn transport, MpZIP4 and MpZIP5 acting as putative Cu transporters.

## Discussion

Transition metal uptake in early divergent land plant groups such as liverworts remains particularly poorly understood. Within the 5-member ZIP family of *M. polymorpha*, functional evidence has so far been restricted to MpZIP3, shown to be involved in Fe transport (Lo et al., 2016). Our work substantially expands the functional characterization of the ZIP family. Here, a combination of approaches including expression analyses, yeast complementation and heterologous expression in *Arabidopsis* provides experimental evidence informing the transport capacities of all 5 MpZIP proteins. In particular, MpZIP1 and MpZIP2 emerge as the primary transporters for Zn acquisition since both were the most overexpressed under Zn deficiency, enriched in rhizoids, complemented a yeast mutant for Zn uptake while restoring Zn accumulation in yeast and Arabidopsis mutants impaired in Zn uptake. Although MpZIP4 and MpZIP5 also displayed Zn transport activity, our data suggest a more prominent role in Cu transport. To our knowledge, these represent the first experimental evidence linking ZIP transporters to Zn and Cu transport activity in *M. polymorpha* (Figure 6).

**Figure 6:**
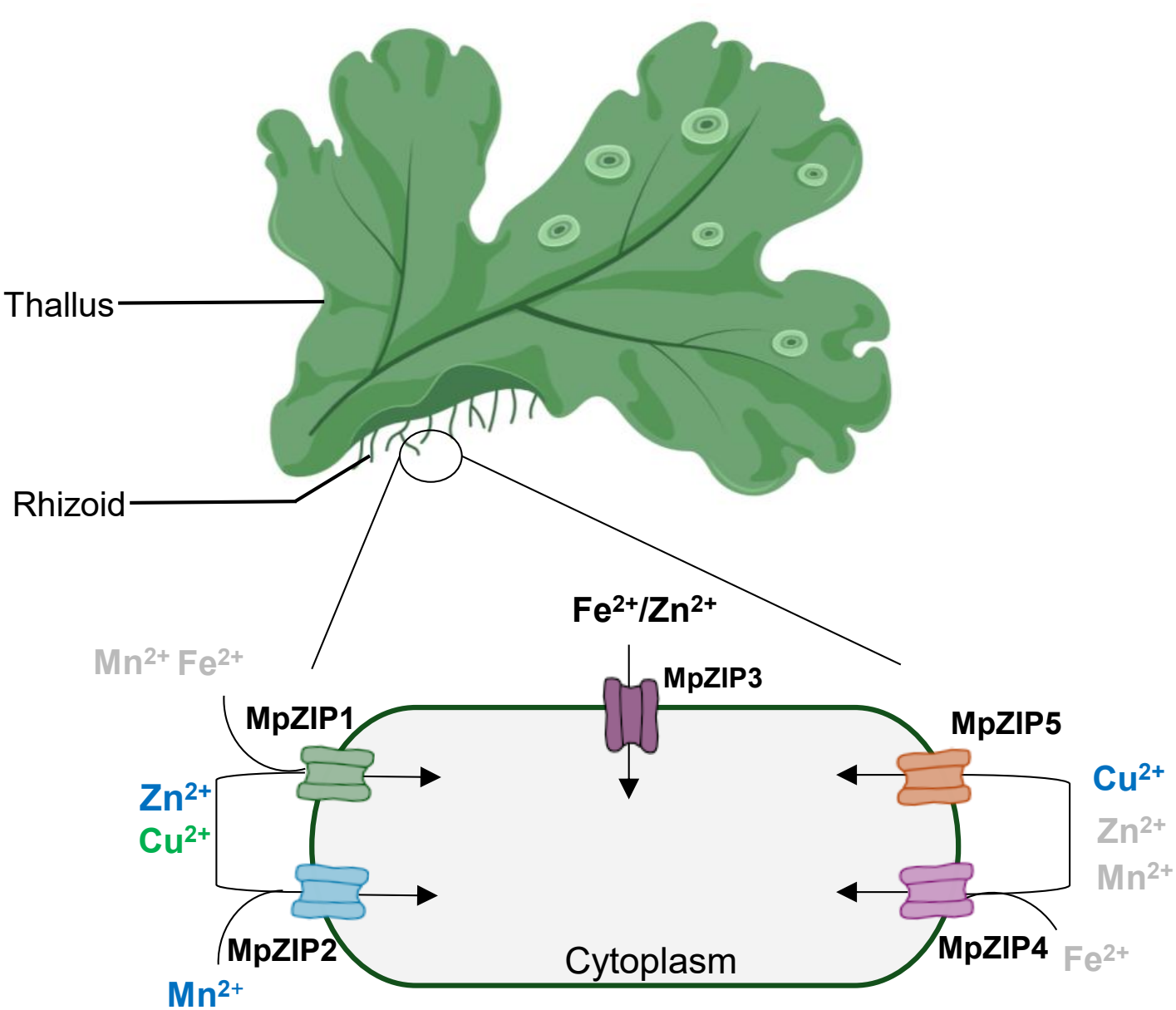
Proposed model for MpZIP transporters functions in *M. polymorpha.* Schematic representation of a rhizoid cell of *M. polymorpha* displaying the 5 MpZIP transporters alongside their proposed substrates and primary functions, based on the work performed for this study. The role of MpZIP3 in Fe and Zn transport is depicted based on data from Lo et al. 2016 and additional experimental evidence obtained in this study. Metal ions indicated in blue represent primary substrates supported by experimental evidence in both yeast and *Arabidopsis*, whereas grey metals denote candidate substrates from yeast and green from plant complementation analysis, requiring further validation. Metal ions indicated in black represent primary substrates supported by experimental *in planta* evidence. Plasma membrane localization is only known for MpZIP3.Thallus drawing created with BioRender.com

### A partially conserved Zn deficiency response

Zn deficiency is the most abundant micronutrient deficiency affecting about 50% of arable lands, thus presenting a high burden for plant health and agriculture globally (Nielsen, 2012). In this context, understanding the mechanisms of Zn uptake and transport is particularly relevant. In angiosperms, Zn deficiency typically causes reduced shoot growth, chlorosis, altered root elongation, and the transcriptional induction of Zn uptake genes (Huang et al., 2020; Lilay et al., 2021; Niehs et al., 2024; Talke et al., 2006). Our findings indicate a partially conserved Zn deficiency response in *M. polymorpha*, characterized by reduced thallus area, chlorosis, and the upregulation of *MpZIP* genes. The ionomic profile of *M. polymorpha* under Zn deficiency also shares key features with *Arabidopsis* despite major anatomical differences between bryophytes and angiosperms, including decreased K levels and reduced Na and Cu accumulation (Robe et al., 2025). Interestingly, unlike *Arabidopsis*, Zn-deficient *M. polymorpha* did not exhibit Mn overaccumulation, suggesting that the transport systems upregulated under Zn deficiency in this species do not mediate substantial Mn uptake. In Brassicaceae, Zn deficiency stimulates root growth through the secretion of Zinc Deficiency Response Peptides (ZDRP) into the rhizosphere, which act as autocrine signals to promote root elongation (Niehs et al., 2024). Although it remains unknown whether an analogous signaling pathway operates in *M. polymorpha*, the increased rhizoid length and density observed under Zn-deficient conditions suggest that similar growth-adjusting mechanisms may exist. Interestingly, *M. polymorpha* forms two distinct types of rhizoids, smooth and pegged rhizoids (Lu et al., 2024). While recent work demonstrated that pegged rhizoids conduct water, direct experimental evidence for rhizoid-mediated mineral uptake has been limited and restricted mainly to phosphate so far (Kanno et al., 2026). Our observations of higher *MpZIPs* mRNA accumulation in rhizoids than in thalli, together with Zn-deficiency-induced rhizoid elongation, may indicate that rhizoids could play an important role in Zn acquisition. These results broaden the functional view of rhizoids beyond mechanical anchoring.

At the molecular level, Zn level is known to be sensed by the Zn Sensor Motif (ZSM) of the 2 key transcriptional factors Basic Region/Leucine Zipper 19 and Basic Region/Leucine Zipper 23 (bZIP19/ bZIP23) which in *Arabidopsis* dimerize under low Zn and bind to Zinc Deficiency Response Element (ZDRE) motifs in the promoter sequences of their target genes induced in Zn-deficiency (Assunção et al., 2010; Lilay et al., 2021). Notably, the closest *M. polymorpha* orthologue of AtbZIP19 and AtbZIP23, MpbZIP13, retains the conserved ZSM (Figure S5A), suggesting a potential evolutionary conservation of bZIP-mediated Zn sensing. This is further supported by the presence of ZDRE motifs in the promoters of *MpZIP1*, *MpZIP2* and *MpZIP3* whose transcript levels are induced under Zn deficiency (Figure 2B, 2C, S5B). Once Zn enters the cell, its subsequent allocation to sink tissues requires coordinated transport and chelation systems across cell types and organs, which in *Arabidopsis* involve multiple transporters and chelators such as nicotianamine and translocation to the xylem (Fanara et al., 2026; Hanikenne et al., 2008; Lee et al., 2021; Lin et al., 2009; Sinclair et al., 2018a). Given the much simpler anatomical organization of *M. polymorpha* rhizoids compared with vascular roots, Zn translocation toward the thallus may rely on a streamlined transport pathway. Notably, as rhizoids are single cells connected symplastically to adjacent thallus cells via plasmodesmata, long distance cell-to-cell Zn transport may also operate symplastically (Hsu et al., 2025). A similar mechanism via plasmodesmata has been proposed in *Arabidopsis*, involving Metal Transport Protein 2 (MTP2) and to contribute to root to shoot translocation (Sinclair et al., 2018).

### ZIPs’ functions as broad substrate metal transporters

ZIP family transporters are well known to mediate the uptake of diverse divalent cations with a broad range of substrates, including in plants Zn, Fe, Mn, Cu, cadmium (Cd), cobalt (Co) and nickel (Ni) (Grotz et al., 1998; Spielmann et al., 2022). Our functional characterization of *M. polymorpha* ZIP proteins aligns with this broad functional framework while revealing substrate preferences among family members, particularly toward Zn and Cu. Although precise kinetic affinities remain to be determined, our results point to a role for MpZIP1 and MpZIP2 primarily in Zn transport, whereas MpZIP4 and MpZIP5 would be predominantly involved in Cu transport. Notably, this functional specialization mirrors their phylogenetic clustering with Arabidopsis ZIP homologs involved in Zn and Cu uptake, respectively, supporting the conservation of distinct functional clades within the plant ZIP family (Figure 2A). Consistent with its previously reported role in Fe transport (Lo et al., 2016), our heterologous complementation assays in yeast confirm that MpZIP3 contributes to Fe acquisition. At the same time, our data point toward a relatively narrow substrate specificity for MpZIP3 compared with other family members. MpZIP3 failed to complement the growth of yeast mutants defective in Cu and Mn uptake and did not alter the ionomic profiles when expressed in wild-type Arabidopsis. However, elemental measurements in yeast suggest that MpZIP3 retains the capacity to mediate Zn transport. Together with the ionomic profiling of *Mpzip3* RNAi lines reported by Lo et al. (2016), which revealed consistently reduced Zn and Mn levels in *M. polymorpha*, as well as the transcriptional upregulation of *MpZIP3* under Zn deficiency, these observations point to an additional role for MpZIP3 in Zn transport. Collectively, our findings suggest that MpZIP3 may act alongside MpZIP1 and MpZIP2 in Zn acquisition while retaining the capacity to transport Fe.

Studying Fe transport remains challenging because Fe behaves distinctly from other metal micronutrients such as Zn, Cu, and Mn. In Strategy I plants such as *M. polymorpha* and *Arabidopsis* ferric Fe must be reduced prior to uptake, making reduction a bottleneck. In addition, ZIP transporters are typically subjected to strong post-translational regulation in response to cellular metal availability, with metal excess frequently triggering transporter turnover and degradation (Castaings et al., 2021; Dubeaux et al., 2018). In *M. polymorpha*, metal-induced trafficking has already been observed for the ACR3 arsenite transporter, which relocalizes at the plasma membrane upon arsenite stress (Bonter et al., 2026). In vascular plants, *Arabidopsis* IRT1 provides a well-characterized model of substrate-dependent regulation: sensing excess non-iron substrates, such as Zn, triggers its phosphorylation, ubiquitination, internalization into endosomal compartments, and subsequent degradation, thereby restricting functional transporter accumulation to conditions where both Fe and secondary metal substrates are limiting (Barberon et al., 2014; Dubeaux et al., 2018; Spielmann et al., 2022). Whether *M. polymorpha* ZIP proteins undergo analogous internalization and turnover remains to be investigated. Such regulatory mechanisms could constrain MpZIP3 or MpZIP4 activity under standard or heterologous growth conditions, and assaying their function across varying secondary metal concentrations may therefore help unmask their full transport capacity. The inability of any *M. polymorpha* ZIP transporters to complement the mutant *irt1* raises the possibility that primary Fe acquisition in this liverwort requires lineage-specific cofactors or post-translational regulation absent in heterologous hosts or else relies largely on alternative systems rather than canonical ZIP proteins. By analogy with green algae such as *Chlamydomonas reinhardtii*, candidate mechanisms for *M. polymorpha* include a high-affinity ferroxidase-ferric permease system such as Ferroxidase 1/ Iron Permease 1 (FOX1/FTR1) or broad-spectrum divalent metal transporters of the NRAMP family (Allen et al., 2007; Rosakis & Köster, 2005). Although *M. polymorpha* was shown to operate a reduction-based Strategy I evidenced by a lower ^56^Fe/^54^Fe isotopic ratio characteristic of reduction-dependent Fe uptake (Lo et al., 2016), a FOX1/FTR1-like pathway is also compatible with an initial reduction step. The presence of orthologous genes encoding the FTR1 Fe permease and NRAMP transporters in *M. polymorpha* further supports this hypothesis (Figure S5C, S5D). Interestingly, Mn accumulation remained largely unchanged across most MpZIP-expressing *Arabidopsis* lines, with an effect observed only for MpZIP2 when expressed under the *pAtZIP3* promoter in *zip3-1* background. Although several MpZIP proteins slightly improved growth in the Mn-uptake-defective yeast mutant *smf1*, the absence of a pronounced Mn phenotype in plants suggests that Mn might not be their primary physiological substrate or that they exhibit relatively low affinity for Mn compared with dedicated transport systems. Instead, endogenous NRAMP family transporters, which are conserved in *M. polymorpha* and represent the major high-affinity Mn uptake route in land plants could potentially play a dominant role in Mn acquisition *in vivo* (Cailliatte et al., 2010; Chang et al., 2020; Vatansever et al., 2016). Clarifying how alternative Fe and Mn pathways, such as FTR1- and NRAMP-mediated systems, operate alongside MpZIP transporters will help define the evolutionary partitioning of micronutrient transport in early diverging land plants.

## Material and methods

### Plant material

Wild type *Marchantia polymorpha* plants were Takaragaike-1 (Tak-1) males (Bowman et al., 2017). WT *Arabidopsis thaliana* plants used throughout this study were in the Columbia-0 (Col-0) genetic background. The *zip3–1* (salk_35_B08, Robe et al., 2025) mutant was obtained from the Nottingham Arabidopsis Stock Center (NASC). The *irt1-2* mutant was obtained from Varotto et al., (2002).The function of *M. polymorpha* ZIP proteins was investigated in WT *Arabidopsis* using constitutive expression lines (3*5S::AtIRT1, 35S::MpZIP1, 35S::MpZIP2, 35S::MpZIP3, 35S::MpZIP4* and *35S::MpZIP5*). Complementation of the *zip3–1* mutant was assessed using *MpZIP1-MpZIP5* expressed under the *AtZIP3* promoter, resulting in the lines *pZIP3::AtZIP3-mCitrine* (Robe et al., 2025), *pAtZIP3::MpZIP1, pAtZIP3::MpZIP2, pAtZIP3::MpZIP3, pAtZIP3::MpZIP4* and *pAtZIP3::MpZIP5*. Constructs generated for this study are described below. Gene numbers: *Mp1g19040* (*MpZIP1*), *Mp5g10490* (*MpZIP2*), *Mp4g19340* (*MpZIP3*), *Mp2g22490* (*MpZIP4*),*Mp7g02450*(*MpZIP5*), AT4G19690 (*AtIRT1*), AT2G32270 (*AtZIP3*).

### Plant growth conditions

For *in vitro* culture, sterile *Marchantia* plants were asexually maintained and propagated through gemmae growth on ½ Gamborg B5 medium (Duchefa G0209) adjusted to pH 5.5 with KOH, under constant LED-source white light (60 μmol/m^2^/s) at 22°C on 90 mm square Petri dishes containing 0.8% (w/v) plant cell culture agar (Duchefa P1001) (Rico-Resendiz et al., 2026). For *Arabidopsis*, prior to sowing, seeds were surface sterilized by agitation in 70% ethanol for 5 minutes, followed by 3 rinses with absolute ethanol and air-drying under sterile flow. Seeds were then sown in lines, with 10-20 seeds per plate depending on the experiment, on 12 × 12 cm square plates containing 50 mL of Hoagland medium described below. After stratification in the dark for 3 days at 4°C, the plates were transferred to growth chambers under continuous day conditions (light intensity ∼100 μE) at 22 °C with ∼50% humidity. For both *M. polymorpha* and *Arabidopsis* grown in -Zn treatments, Zn was omitted from the medium, although trace amounts may have been introduced through the agar. The Hoagland nutrient solution consisted of KH₂PO₄·3H₂O (2.5 mM), KNO₃ (5 mM), MgSO₄ (2 mM), Ca(NO₃)₂ (2 mM), H₃BO₃ (70 μM), CoCl₂ (10 nM), CuSO₄ (500 nM), ZnSO₄ (1.2 μM), MnSO₄ (14 μM), Na₂MoO₄ (0.3 μM), and Fe(III)-EDTA (50 μM), with the pH adjusted to 5.7 using HCl. For ionomic analysis of agar grown plants, plants were vertically (*Arabidopsis*) or horizontally (*M. polymorpha*) grown for 3 weeks under the above-described conditions. For soil experiments, plants were cultivated under long-day conditions (16 h light / 8 h dark), with a light intensity of 150–180 μE, at 20 ± 2 °C and 60–70% relative humidity. Similar growth conditions were used for plant transformation and seed amplification in *Arabidopsis*.

### Chlorophyll extraction and quantification

Total chlorophyll was extracted from thalli of *M. polymorpha* grown on plates. To ensure accuracy, samples were weighed using a precision balance immediately after excision to determine the fresh weight. Extraction was performed using N,N-dimethylformamide (DMF, Thermo Scientific) at a ratio of 20:1 (v/w). Samples were incubated overnight at 4°C in the dark to allow complete pigment leaching. Following incubation, a uniform volume was transferred to a 96-well UV-Star microplate (Greiner Bio-One, Ref: 655801, Lot: E231136U). Absorbance was recorded at 647 nm and 664 nm using a Tecan Spark microplate reader, with multiple blanks of pure DMF subtracted from the sample readings to account for solvent background. To ensure reproducibility across samples within each experiment, a strictly identical volume was maintained for every well. The chlorophyll concentration was calculated using the formula: total chlorophyll (μg.mL^-1^) = (17.67 * A_647_) + (7.12 * A_664_) (Porra et al., 1989) and values were normalized to the total extraction volume and initial FW.

### Thallus and rhizoid measurements

For macroscopic phenotypic characterization of *M. polymorpha*, rhizoid length, thallus area and rhizoid area were quantified using Fiji (Schindelin et al., 2012) from scanned images of plates containing plants grown horizontally for 30 days. Representative examples of area measurement are shown in Figure S1B.

### RNA extraction and cDNA synthesis

Plant material (shoots, roots or whole thallus) was harvested and immediately flash-frozen in liquid nitrogen (N₂) to preserve RNA integrity. To facilitate clean rhizoids collection without agar contamination, plants were grown vertically so that rhizoids developed along the surface of the medium rather than growing into it (Mase et al., 2022). Frozen samples were mechanically ground using a tissue lyser pre-cooled with a chilled metal block, maintaining cryogenic conditions throughout the process. Total RNA was extracted using TRIzol reagent (Invitrogen™), followed by phase separation with chloroform:isoamyl alcohol. The aqueous phase containing RNA was recovered and subjected to further purification using silica column-based kits according to the manufacturer’s instructions (Qiagen RNeasy Plant Mini Kit, ref. 74904; RNeasy MinElute Cleanup Kit, ref. 74204), including on-column DNase digestion (RNase-Free DNase Set, ref. 79254) to eliminate genomic DNA contamination. RNA quantity and quality were assessed prior to downstream applications. First-strand cDNA synthesis was performed using the Thermo Scientific Maxima First Strand cDNA Synthesis Kit (Thermo Scientific™). A total of 1µg of purified RNAs were used for 20 μL of reverse transcription reaction. The resulting cDNAs were then diluted to a final concentration of 7.5 ng/μL using nuclease-free water. For subsequent quantitative real-time PCR analyses (qPCR), 2 μL of diluted cDNA were used per reaction.

### Quantitative real-time PCR (RT-qPCR)

Quantitative real-time PCR (RT-qPCR) was carried out using a SYBR Green-based detection system (Applied biosystems) on a real-time PCR instrument (Applied Biosystems QuantStudio5 Real-Time PCR Systems). Each reaction contained SYBR Green master mix, gene-specific primers (final concentration 0.2 µM), and 15 ng of cDNA template. Thermal cycling conditions followed a two-step amplification protocol, including an initial denaturation step followed by 40 amplification cycles of denaturation and annealing/extension. Melting curve analysis was performed at the end of each run to verify amplification specificity. Relative gene expression levels were calculated using the 2^−ΔΔCt^ method, with a validated reference gene used for normalization (Livak and Schmittgen, 2001).

### Phylogenetic tree construction, AlphaFold predictions and sequence alignment

Protein sequences for *Arabidopsis* ZIP family members were retrieved from TAIR (https://www.arabidopsis.org) and those for *M. polymorpha* were retrieved from MarpolBase (https://marchantia.info/). Phylogenetic relationships were defined using Phylogeny.fr (http://www.phylogeny.fr/). MpZIP protein structures were predicted using AlphaFold (https://alphafoldserver.com/). Protein sequences were aligned using https://www.ebi.ac.uk/jdispatcher/msa/muscle. Signal peptides was predicted using https://services.healthtech.dtu.dk/services/SignalP-6.0/. As motif sequence for *ZDRE* element, we used TGTCGACA (Assunção et al., 2010).

## Constructions

Plasmids were generated using Gibson and Multisite Gateway cloning techniques (Thermo Fisher Scientific). All DNA fragments were amplified using KOD One™ DNA Polymerase (Merck) following manufacturer instructions. Total RNA was extracted from *M. polymorpha* Tak-1 plants grown under control conditions as described above and reverse-transcribed into complementary DNA (cDNA). For yeast complementation assays, *MpZIPs* cDNAs were amplified using specific primers (Table S2) and were then inserted by Gibson assembly in the *pDR196* yeast expression vector (Meyer et al., 2006). To study MpZIP functions in *Arabidopsi*s, the 5 *MpZIP* cDNA versions were amplified using specific primers and inserted by Gibson assembly in a modified *pDONR221*, containing restriction enzyme sites for cloning instead of ccdB and CmR cassettes. The 3.6 kb *pAtZIP3* promoter was previously described (Robe et al., 2025). Entry plasmids containing the *pAtZIP3* or CaMV *35S* promoters were recombined with *pEN-L1-cMpZIP-L2* and *pEN-R2-tHSP18.2-L3* (terminator) into the destination vector pFR7m34GW (Kalmbach et al., 2023) containing the Fast-red cassette for fluorescence-based seed selection. All intermediates and final constructs were sequenced (Sanger DNA sequencing) before transformation into yeast or *Agrobacterium*. For *Arabidopsis* transformation, *Agrobacterium* strain GV3101 were transformed by electroporation and subsequently used for transformation via the floral-dip method (Clough et al., 1998). Transformed seeds (T1) were selected based on their red fluorescence, amplified and mono-insertional T2 were subsequently selected. All experiments were performed on multiple independent T1 lines unless otherwise stated in the figure legend. Expression of the transgenes was confirmed in two mono-insertional T2 after red fluorescence selection.

### Yeast Transformation and complementation assays

The yeast *Saccharomyces cerevisiae* strains used in this study included the zinc-uptake-deficient *zrt1zrt2* double mutant (*MATα ade6 can1 his3 leu2 trp1 ura3 zrt1::LEU2 zrt2::HIS3;* DY1457 background, Zhao and Eide., 1996), the *ctr1* mutant (*MAT*a *his3::1 leu2::0 met15::0 ura3::0 ctr1::kanMX4;* Euroscarf deletion strain, Dancis et al., 1994), the *smf1* mutant (*MATα lys2 ade2 trp1 ura3 smf1::HIS3*; Korshunova et al., 1999), and the *fet3fet4* double mutant (*MATa/MATα ade2/+ can1/can1 his3/his3 leu2/leu2 trp1/trp1 ura3/ura3 fet3-2::HIS3/fet3-2::HIS3 fet4-1::LEU2/fet4-1::LEU2;* Dix et al., 1994). Yeast transformations were performed using one-step transformation protocol (Chen et al., 1992) either with the empty *pDR196* vector, or *pDR196* vector containing *MpZIPs* or *AtZIP3.* Positive clones were recovered on Synthetic Defined (SD) without Uracil (URA) selection medium containing 0.078% CSM-URA (Complete Supplement Mixture), 2% glucose, 0.67% YNB (yeast nitrogen base without amino acids) and 2% agar, and verified by PCR. For drop tests, yeast transformants were grown overnight in 2 mL SD-URA liquid medium. Following incubation, yeast cultures were washed 3 times with 2 mL sterile Milli-Q water. For the *fet3fet4* complementation assays, cultures were washed 5 times to ensure sufficient removal of residual Fe. Each washing step consisted of centrifugation at 3,000 rpm for 3 min, removal of the supernatant, and resuspension of the yeast pellet in 2 mL sterile Milli-Q water. Following the final wash, yeast cells were resuspended in 2 mL sterile Milli-Q water, and the cell density was measured at 600 nm (OD₆₀₀). Cultures were diluted with sterile Milli-Q water to obtain a final OD₆₀₀ of 1.00. Four to five successive 10-fold serial dilutions were then prepared. A volume of 5 μL of each dilution was then spotted onto SD-URA plates as a growth control, selective –URA plates, and selective plates containing the appropriate metal chelator: ethylene glycol tetraacetic acid (EGTA, Sigma-Aldrich) for Zn and Mn (Lee et al., 2021, Pedas et al., 2008) deficiencies or bathophenanthrolinedisulfonic acid (BPDS, Sigma-Aldrich) for Fe and Cu deficiency (Hassett et al., 1995). For +URA plates, uracil (ref) was added at a final concentration of 20 µg/mL. Yeast transformed with the empty vector (EV) were used as negative controls. For the *zrt1zrt2* Zn uptake-deficient yeast strain, yeast expressing *AtZIP3* were used as a positive control (Robe et al., 2025). Plates were then incubated at 28°C for 3 to 6 days, depending on the strain.

### Inductively Coupled Plasma Optical Emission Spectrometry (ICP-OES)

For ICP-OES elemental analyses, *Arabidopsis* and *M. polymorpha* plants were grown for 3 weeks either *in vitro* on Hoagland medium or in soil. For yeast, overnight cultures grown in SD-URA at 28 °C with shaking at 160 rpm were collected and analyzed. Shoots and roots of *Arabidopsis* were separated using a scalpel blade and processed independently alongside *M. polymorpha* whole thalli (with rhizoids). To remove apoplastic and surface-bound metal ions, plant tissues were desorbed by washing in 10 mM Na_2_EDTA (pH 5.7) for 10 min, followed by 3 thorough rinses with ultrapure Milli-Q water. Excess moisture was blotted using paper towels, and samples were transferred into 2 mL microcentrifuge tubes and dried at 65 °C for at least 72 h prior to digestion. For yeast Zn content measurements, overnight cultures of the *zrt1zrt2* mutant strain harboring the empty vector *pDR196*, *MpZIP* constructs, or *AtZIP3* were grown in SD-URA medium. Cells were harvested by centrifugation at 3,000 × g for 5 min, and the supernatant was discarded. Cell pellets were resuspended and subsequently washed in 10 mM Na_2_EDTA (pH 5.7) for 5 min to remove externally bound metals and rinsed 3 times with Milli-Q water before drying at 65 °C for at least 72 h prior to digestion and elemental analysis. Elemental analyses were performed by ICP-OES at the ICP center of the University of Geneva. Briefly, samples were digested in nitric acid (67%, trace metal grade) using closed-vessel digestion tubes (DigiTUBES, SCP Science). Alongside studied samples, method blanks and quality control (QC) samples at multiple concentration levels were prepared and processed under identical conditions. QC samples were generated by spiking with certified mono-element standard solutions (Cu, Fe, K, Mn, Zn) to assess accuracy and reproducibility. Elemental analysis was conducted using an ICP-OES system (Thermo Fisher Scientific iCAP PRO XP Duo) equipped with a MiraMist nebulizer and cyclonic spray chamber. Measurements were performed using both axial and radial plasma views, with multiple emission lines selected for each element to minimize spectral interferences. Instrument calibration was achieved using external standards prepared from commercial mono-element solutions and internal standardization was applied using yttrium (Y) to correct for matrix effects. Instrument performance was monitored through repeated analysis of calibration standards and QC samples throughout the analytical sequence. Data acquisition and primary processing were performed using Qtegra software, followed by downstream analysis and statistical evaluation (e.g., accuracy and precision) using spreadsheet software.

## Statistical analysis

All statistical analyses were performed in R. (R Core Team, 2026). Data were first assessed for normality and homoscedasticity using the Shapiro-Wilk test and Bartlett’s test, respectively (*P <* 0.05). For data pairwise comparisons: when the hypothesis of normally was not rejected but variances were significantly different (*P* < 0.05), Welch’s t-test was used and when the hypothesis of normality was rejected, the non-parametric Wilcoxon rank-sum test (Mann–Whitney U test) was used, regardless of variance homogeneity. For multi-group comparisons: one-way analysis of variance (ANOVA) was used when the assumptions of normality and homogeneity of variances were satisfied, followed by Tukey’s Honestly Significant Difference (HSD) test for post hoc comparisons. When these assumptions were not satisfied, the non-parametric Kruskal-Wallis test was used for one-way comparisons, followed by a non-parametric multiple-comparison procedure implemented in the agricolae R package. Experiments were performed at least 3 times (except relative mRNA level analysis of the transgene in T2 line, Figure S3B, S4).

## Acknowledgment

We would like to thank Lothar Kalmbach for sharing the pFR7m34GW plasmid. We thank Michael Hothorn for constructive comments of the manuscript and support with *M. polymorpha* experiments. We thank Sophie Michalet and the ICP-MS center at the University of Geneva for support with ionomic analyses. We would like to thank also Catherine Curie and Léon Dirick for sharing the yeast strains and Florence Vignols for sharing the pDR196 plasmid. We also extend our thanks to the Photonic Biomaging Center at the University of Geneva as well as Isabelle Fleury for her help with plant propagation. This work was supported by the SNSF (PCEGP3_187007) and by the state of Geneva.

---

**Figure S1.**
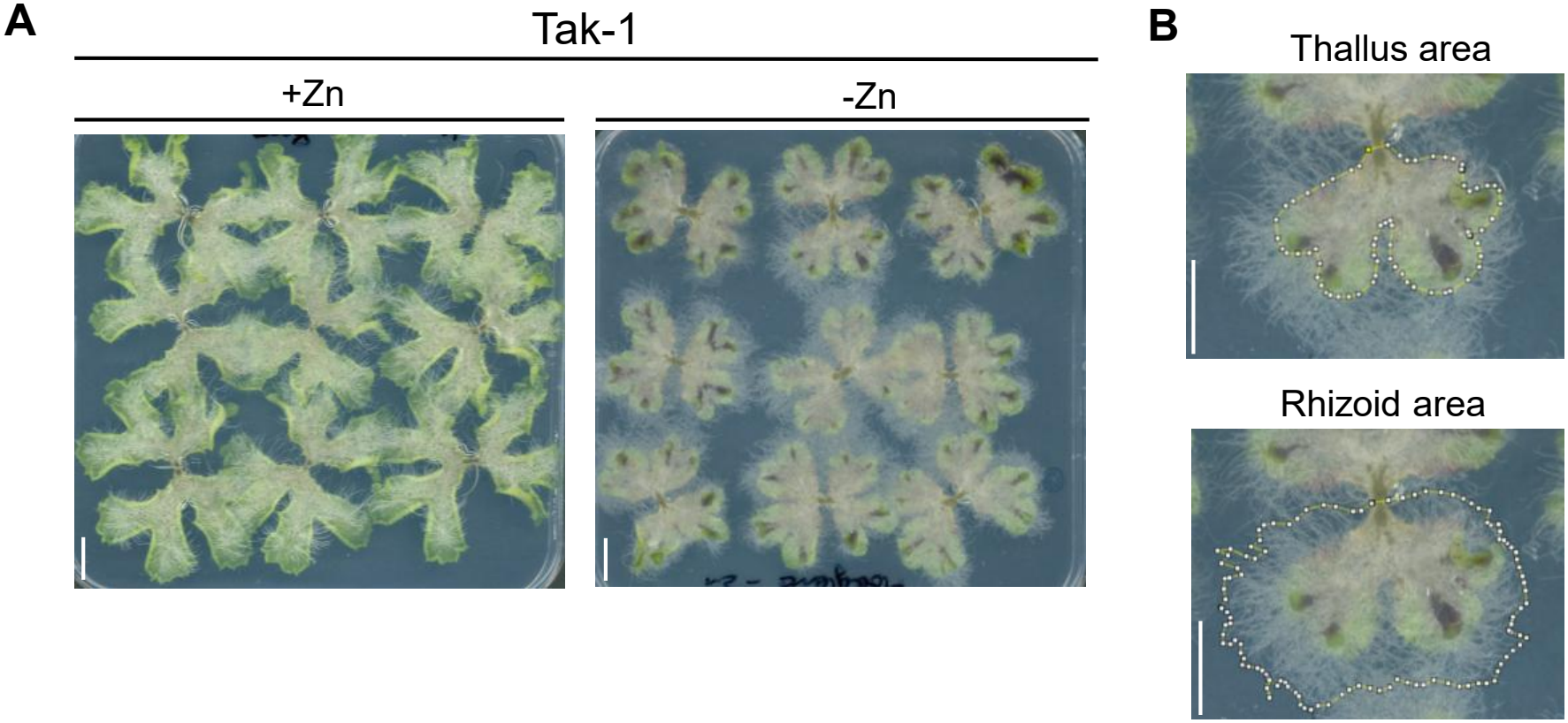
Zinc deficiency affects *Marchantia polymorpha* rhizoids. **(A)** View of the rhizoids of Tak-1 plants grown under Zn-sufficient (+Zn, left) and Zn-deficient (-Zn, right) conditions for 3 weeks corresponding to the bottom view of the plates shown in Figure 1A. Scale bar: 1cm. **(B)** Close up views from A illustrating an example of thallus and rhizoid area measurements. Scale bar: 1 cm. The rhizoid image is the same as the one shown in Figure 1E for -Zn.

**Figure S2.**
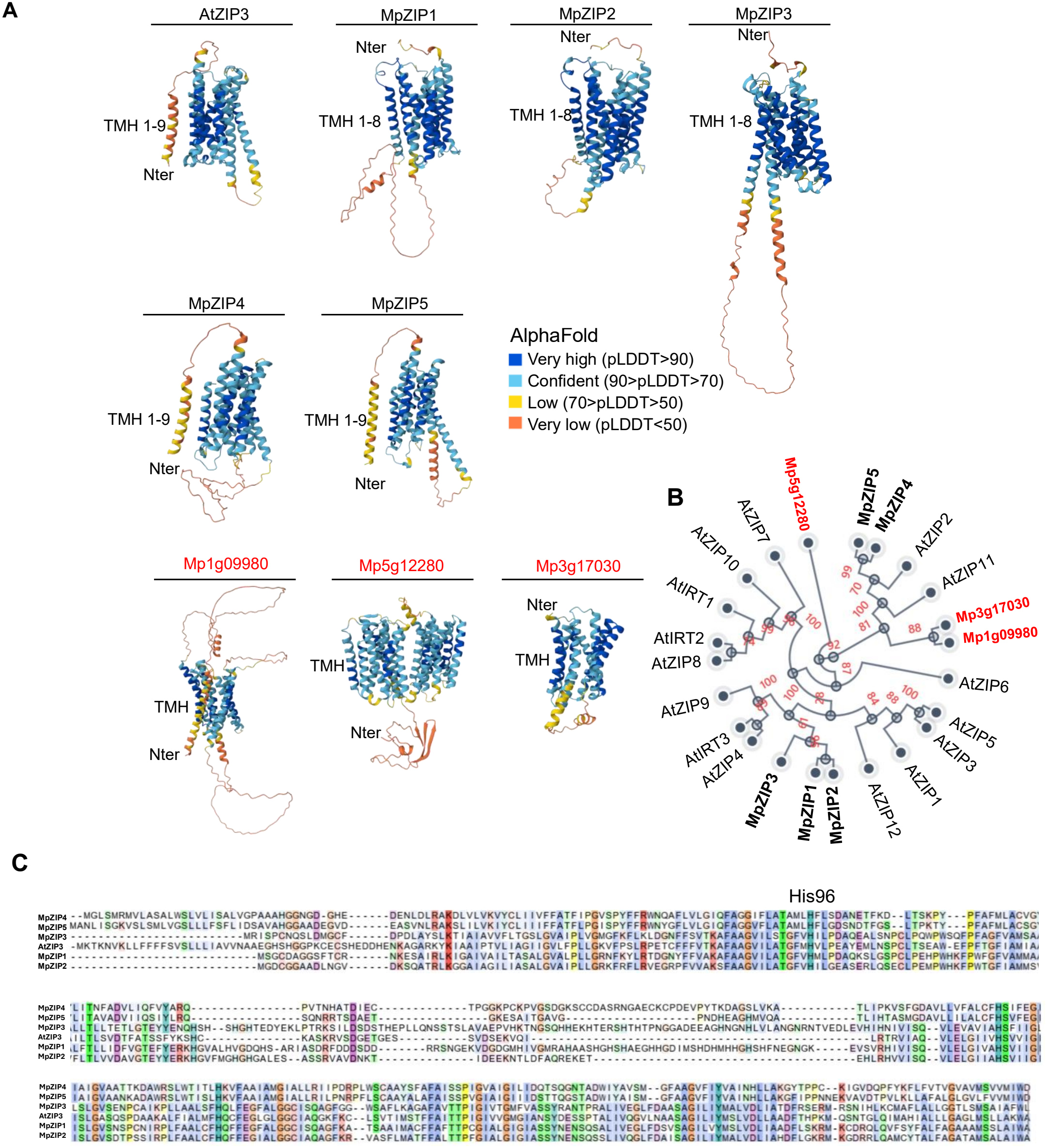
Predicted protein structure and sequence comparison of MpZIP transporters. (**A**) Predicted 3D structures of *Arabidopsis* ZIP3 (AtZIP3) and the 8 *M. polymorpha* ZIP generated using AlphaFold3. TMH: Transmembrane helix. Structures were orientated with the long cytosolic loop in the cytosol. AtZIP3 was selected as a ZIP model of Zn transporter. For AtZIP3, MpZIP4 and MpZIP5, the first TMH is predicted to be a signal peptide. (**B**) Phylogenetic tree of the 15 members of AtZIP and the eight members of MpZIP. The 3 non-canonical MpZIP are indicted in red. The tree was generated using protein sequences with Phylogeny.fr (**C**) Arabidopsis ZIP3 (AtZIP3) and the 5 *M. polymorpha* ZIP proteins (MpZIP) alignment using https://www.ebi.ac.uk/jdispatcher/msa/muscle. Same colors indicate similar amino acids. The conserved Histidine (His) at position 96 is indictaed.

**Figure S3.**
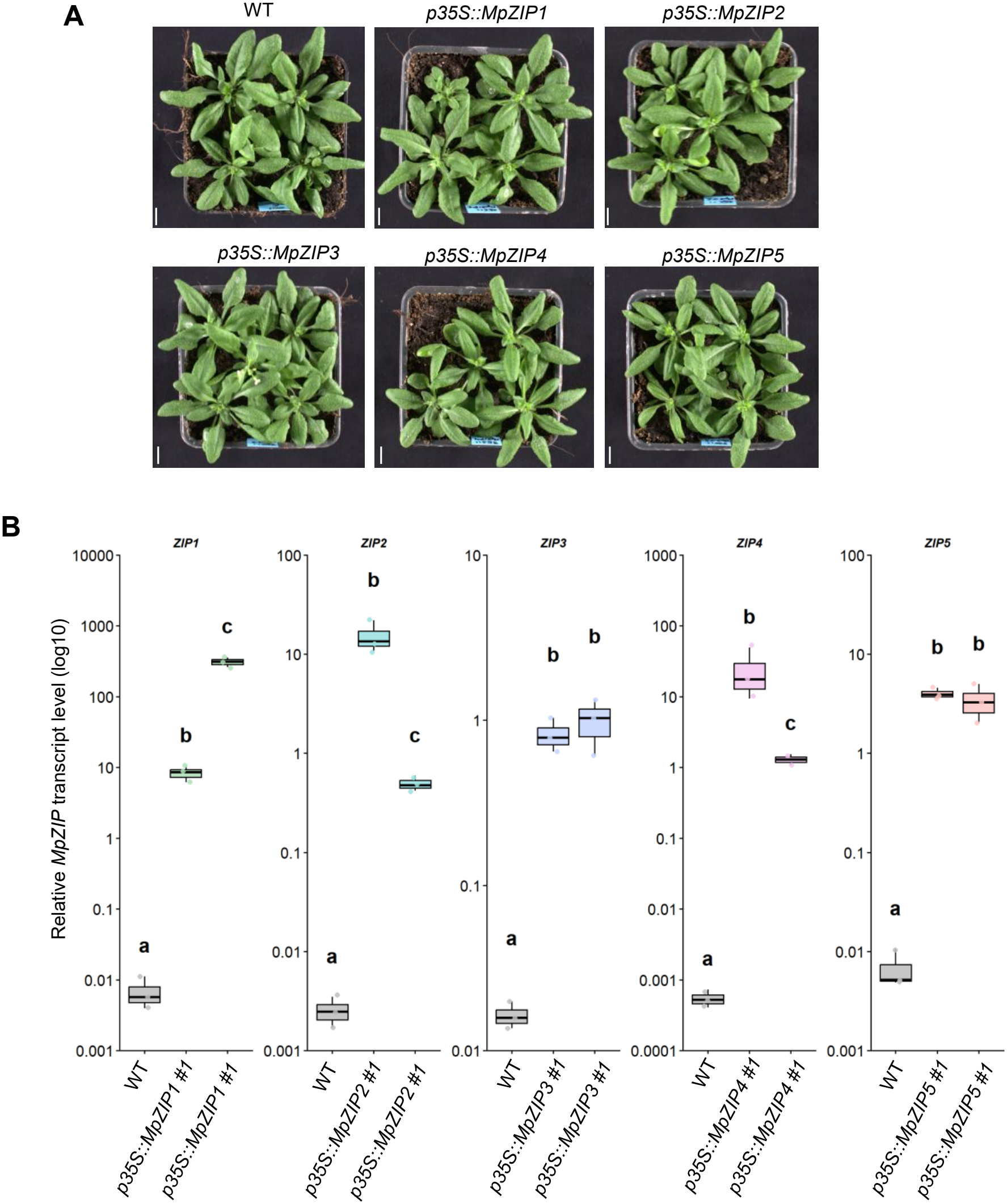
Phenotype of *Arabidopsis* plants overexpressing *MpZIPs.* (**A**) Representative images of WT plants and *MpZIP1-5* overexpressing lines (T1 plants) grown on soil for 3 weeks. Scale bar: 1cm. (**B**) Relative transcript levels of *MpZIP* in roots of WT plants and *MpZIP1-5* overexpressing lines grown for 2 weeks on control Hoagland media agar plates. Each dot represents one biological replicate. n=3 to 4, each biological replicate is a pool of at least 10 independent roots from two independent T2 lines. Data are represented as a boxplot with individual data overlaid. Black lines of the boxplots represent the median. Statistically significant differences between genotypes were determined on log2-transformed values by one-way ANOVA followed by Tukey’s HSD test, or by Welch’s ANOVA followed by pairwise Welch t-tests with Holm p-value adjustment depending on normality and variance assumptions (P < 0.05; different letters indicate significant differences between genotypes).

**Figure S4:**
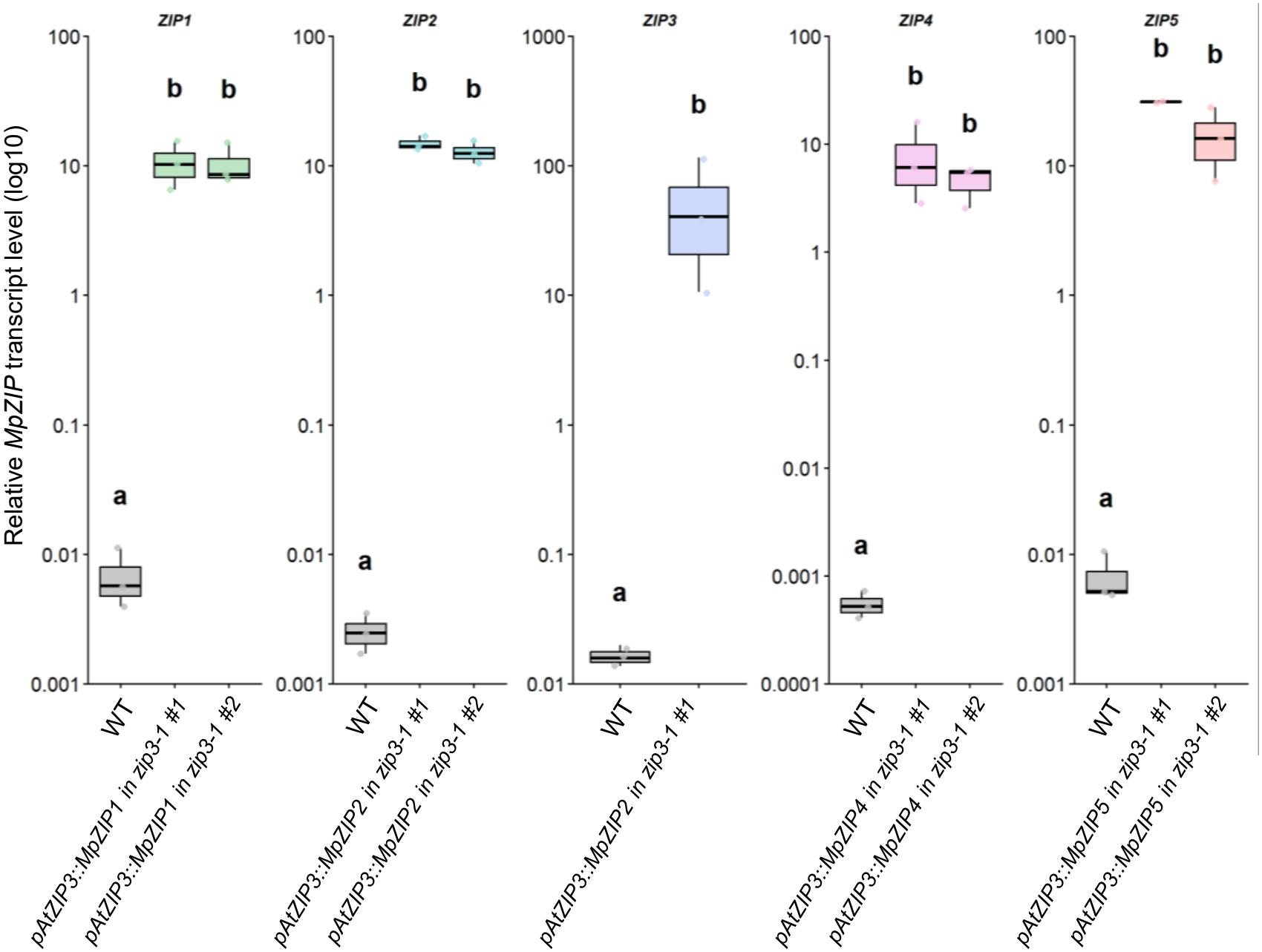
*MpZIP* expression in *Arabidopsis.* Relative transcript levels of *MpZIP* in roots of WT plants and *zip3-1* mutants expressing *MpZIP* individually under *pAtZIP3* promoter grown for 2 weeks on control Hoagland media agar plates. Each dot represents one biological replicate. n=3 to 4, each biological replicate is a pool of at least 10 independent roots from 2 independent T2 lines. Data are represented as a boxplot with individual data overlaid. Black lines of the boxplots represent the median. Statistically significant differences across lines were determined on log2-transformed values by one-way ANOVA followed by Tukey’s HSD test, or by Welch’s ANOVA followed by pairwise Welch t-tests with Holm p-value adjustment depending on normality and variance assumptions (P < 0.05; different letters indicate significant differences between genotypes). Note that the WT values are identical to those shown in Fig. S3B, as both panels originate from the same experiment conducted simultaneously using the same WT.

**Figure S5.**
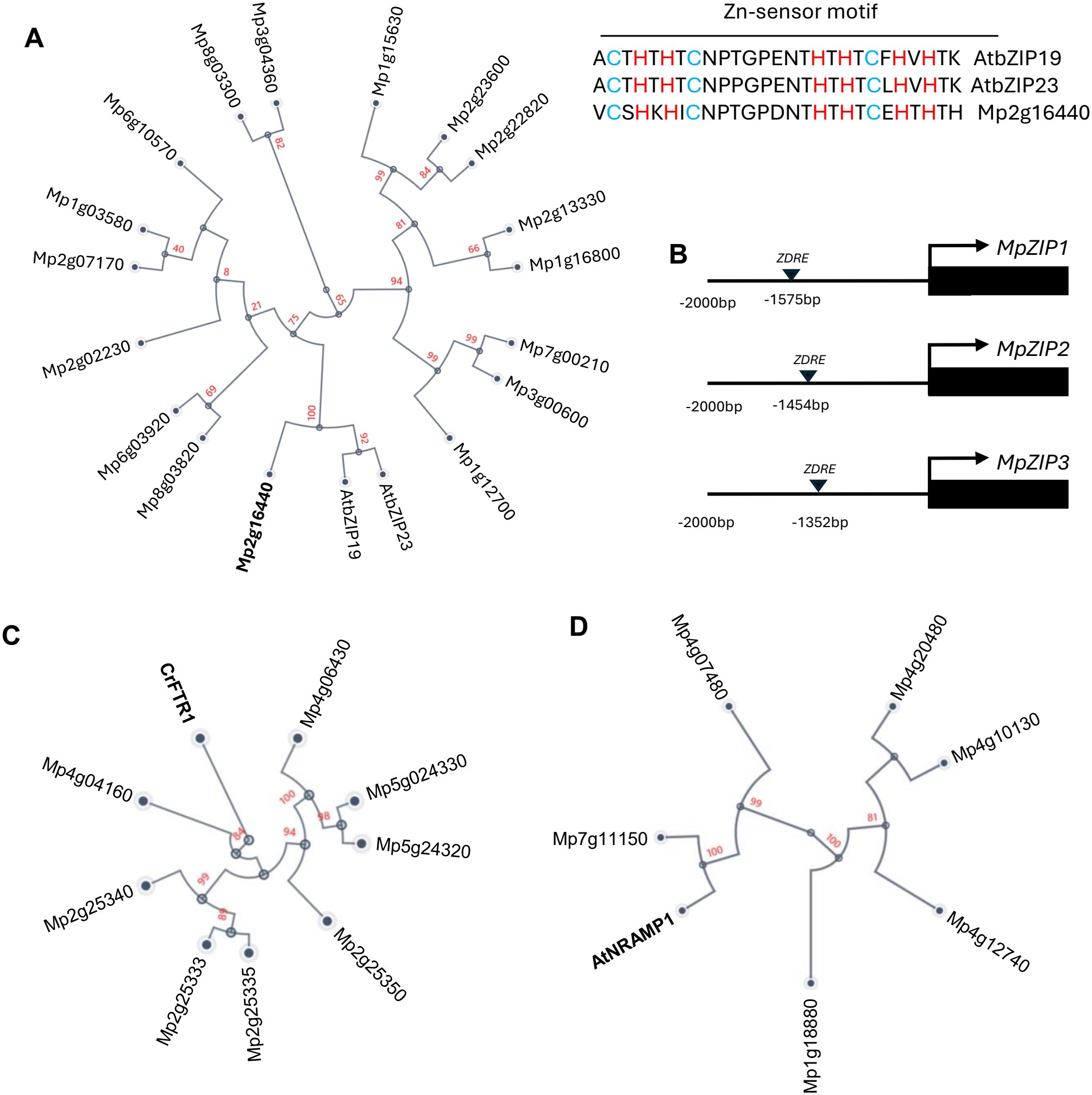
Phylogenetic relationships of MpbZIPs, FTR1 and NRAMP homologs between *Arabidopsis* and *M. polymorpha.* (**A**) Phylogenetic tree of the *M. polymorpha b*ZIP family with the *Arabidopsis* Zn sensor bZIP19 and bZIP23. The conserved sequence of the Zn sensor motif between bZIP19, bZIP23 and their closest homolgue Mp2g16440 (in bold) is highlighted. (**B)** Schematic representation of the 2,000-bp promoter regions upstream of *MpZIP1*, *MpZIP2*, and *MpZIP3*, indicating the positions of putative Zinc Deficiency Response Elements (*ZDREs*; inverted triangles) relative to the start codon (black angled arrow). (**C**) Phylogenetic trees of the *M. polymorpha FTR1* family with the *Chlamydomonas reinhardtii* FTR1 (CrFTR1) transporter and the (**D**) *M. polymorpha NRAMP* family with the *A. thaliana* NRAMP1 (AtNRAMP1) transporter. A, C, D Trees were generated using protein sequences with Phylogeny.fr.

